# Gut-derived sphingolipids buffer neurodevelopmental wiring errors

**DOI:** 10.64898/2026.12.07.772049

**Authors:** Wenyue Wang, Xiaoyan Gao, Reshma Navaneetha Kumar, Roger Pocock

## Abstract

The ability to correct neurite pathfinding errors is fundamental for the assembly of nervous systems, yet the factors that influence the emergence and resolution of these defects are poorly understood. Here we show that elevated intestinal sphingomyelin non-cell-autonomously induces transient neurite pathfinding defects in *Caenorhabditis elegans* mechanosensory neurons. Loss of the intestinal acid sphingomyelinase ASM-2, which hydrolyses sphingomyelin to ceramide, causes neurite defects that are rapidly corrected during development. Mechanistically, elevated sphingomyelin promotes MEC-2/stomatin condensate accumulation in neurites, which is sufficient to induce transient pathfinding defects. Disrupting the physical coupling between MEC-2/stomatin and the DEG/ENaC mechanotransduction channel, extracellular matrix or microtubule cytoskeleton suppresses these defects, positing that sphingolipid-dependent alterations in mechanosensory neuron connectivity underlie aberrant neurite behaviour. We further identify the conserved kinase scaffold protein SAX-2/Fry as a key mediator of developmental resilience, required for the correction of early neurite errors. Strikingly, combined loss of ASM-2 and SAX-2/Fry converts transient developmental defects into progressive premature neurite aging. Together, these findings uncover how gut-to-neuron lipid transfer buffers neurodevelopmental wiring errors and uncover a mechanistic framework for how metabolic dysfunction and genetic mutations may cooperatively intersect to drive neurodevelopmental disorders.

## MAIN TEXT

Functional nervous system assembly relies on highly conserved guidance systems that precisely sculpt neurite architecture^1,2^. Extending neurites integrate a complex array of chemical and physical cues, including attractive and repulsive guidance signals, substrate stiffness, and physical barriers, to establish connections with their target cells ^2^. The complexity and intrinsic noise of these inputs can lead to transient pauses or navigation errors before corrective guidance restores the appropriate trajectory^3^. This probabilistic mode of neurite navigation confers robustness to nervous system assembly, such that wiring defects typically remain undetected unless major guidance pathways are disrupted^4^. Consequently, identifying factors that influence transient errors during neural circuit formation remains a central challenge in developmental neurobiology.

Lipid rafts are specialized plasma membrane microdomains that serve as key structural mediators of neurite development^5^. These domains shape growth cone responses to environmental cues by concentrating guidance receptors and their signalling machinery, organizing cytoskeletal networks, and regulating membrane fluidity. The sphingolipid- and cholesterol-rich composition of lipid rafts is crucial for their biophysical properties and, consequently, for neurite behaviour. Given the central role of sphingolipids in lipid raft function, we investigated whether disruption of sphingolipid homeostasis compromises the robustness of neurite development. To address this question, we used the highly stereotyped PLM mechanosensory neurons of *Caenorhabditis elegans*, which permit quantitative analysis of neurite growth dynamics *in vivo*^6,7^. Our analysis found that animals lacking either the acid ceramidase ASAH-1 or the acid sphingomyelinase ASM-2 exhibited aberrant neurite hooks during early larval development. Notably, these defects were absent in mature mutant animals lacking these sphingolipid enzymes and were not observed in wild-type controls. Longitudinal analyses revealed that neurite misrouting caused by sphingolipid imbalance is corrected within hours, indicating that disrupted sphingolipid metabolism increases the incidence of transient wiring errors rather than causing persistent defects.

Genetic analysis demonstrated that the transient neurite abnormalities arise non-cell-autonomously from altered intestinal sphingomyelin metabolism. The formation of PLM neurite defects required an intact mechanical signalling axis linking the extracellular matrix, the DEG/ENaC mechanotransduction channel, MEC-2/stomatin and the α/β-tubulin microtubules. We further found that intestinal sphingomyelin regulates the spatial organization of MEC-2/stomatin, a key molecular interface between mechanosensory signalling and microtubule architecture^8–11^. Elevated sphingomyelin levels increased both the abundance and crowding of MEC-2/stomatin condensates within PLM neurites, and independent elevation of condensate density was sufficient to phenocopy the transient neurite defects. These findings identify a mechanism by which intestinal lipid metabolism can shape neuronal architecture through the biophysical organization of membrane-associated signalling complexes.

We discovered that the conserved kinase scaffold protein SAX-2/Fry^6^ was required for the correction of neurite defects in animals with sphingolipid dysregulation. Strikingly, simultaneous loss of ASM-2 and SAX-2/Fry not only prevented correction of neurite errors but also accelerated neurite aging. This reveals a genetic-metabolic two-hit interaction that exposes latent vulnerabilities in neurite maintenance. Together, our findings uncover a gut-to-neuron metabolic signalling axis that governs the balance between vulnerability and resilience during neurite development and provide insights into the potential for nutritional interventions to limit neurodevelopmental disorders.

## RESULTS

### Loss of acid ceramidase-1 causes neurite defects that are subsequently resolved

Although acid ceramidases are essential sphingolipid metabolic enzymes implicated in neuronal health, their role in shaping neurite architecture *in vivo* is not well defined. To examine the function of acid ceramidases during neurite development, we employed the *C. elegans* PLM neuron *in vivo* model. The PLM cell body is located in the tail and extends a short posteriorly directed neurite and long anteriorly directed neurite during embryonic and larval development (Fig. 1a)^12^. PLM neurite outgrowth is defined by three phases^6^. In phase I, from 0-3h post-hatch (PH), the PLM neurite grows more rapidly than the animal. In phase II, from 5-11h PH, the PLM neurite grows slower than the animal. In phase III, from L2 larvae to adult, the PLM neurite grows at an equal rate to the animal. In addition to differences in PLM outgrowth speed, the tissue environment experienced by PLM neurites also changes during development. During the L1 stage, PLM neurites are located adjacent to muscle and intestine, whereas with maturation they become embedded in the hypodermis^13,14^. During late L1 development, the unembedded tissue environment together with the slowing of PLM neurite outgrowth, may provide a developmental window for neurite refinement, allowing outgrowth errors to be resolved and for revealing mechanisms that govern distinct aspects of neurite growth and remodelling.

**Figure 1.**
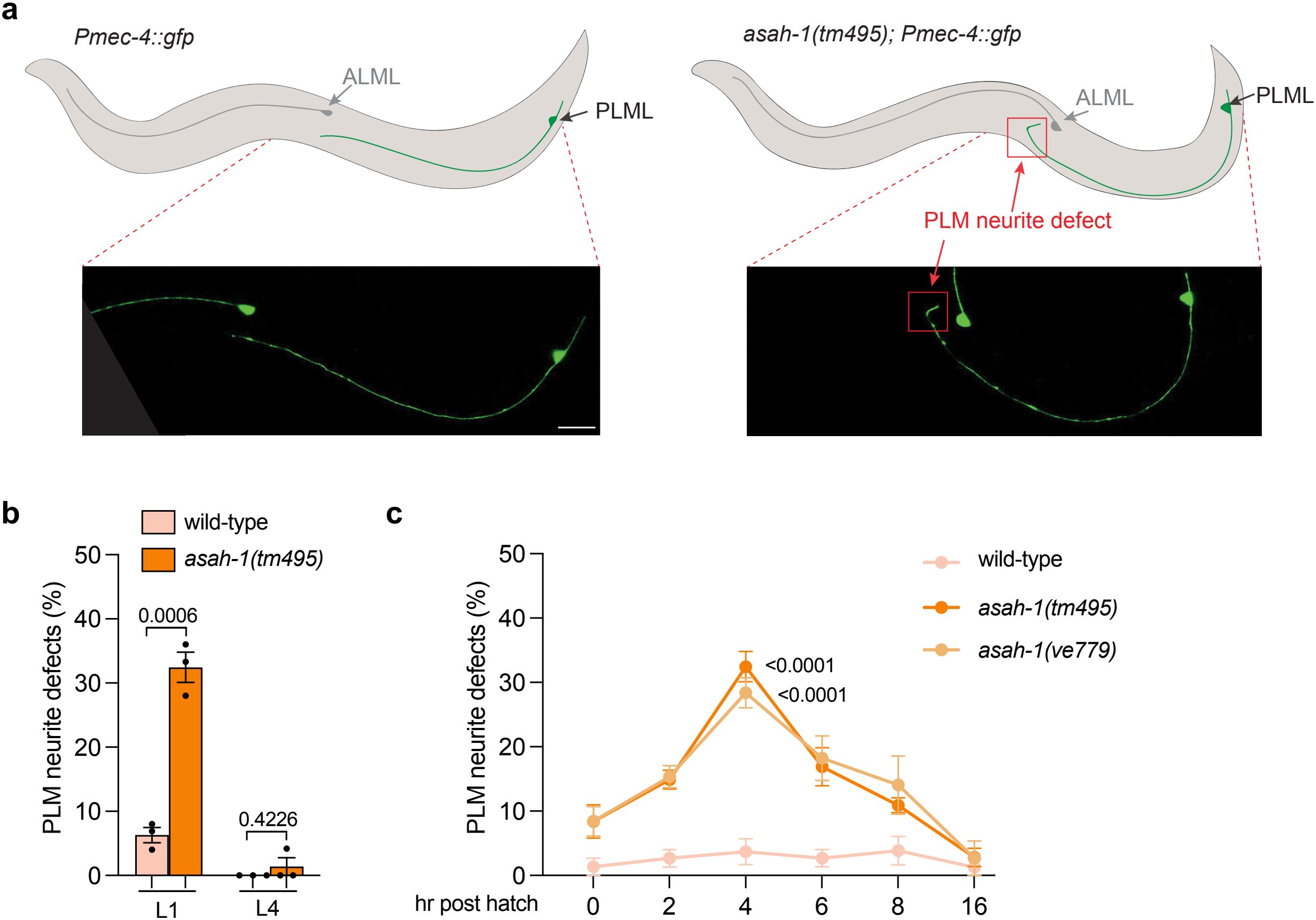
Dysregulated sphingolipid metabolism causes neurite defects that are resolved. **a**, Schematics (top) and fluorescent micrographs (bottom) of posterior lateral mechanosensory left (PLML) anatomy in wild-type (left) and *asah-1(tm495)* (right) animals expressing the *Pmec-4::gfp* transgene (*zdIs5*). Left lateral view, anterior to the left. Scale bar, 10 μm. **b**, Quantification of PLM neurite defects in L1 and L4 larvae of wild-type, *asah-1(tm495)* animals. **c**, Quantification of PLM neurite defects at 0, 2, 4, 6, 8 and 16h post-hatch (PH) of wild-type, *asah-1(tm495)* and *asah-1(ve779)* animals. *P* values were determined using a one-way analysis of variance (ANOVA). Error bars indicate the s.e.m. Source data are provided.

We observed that loss of the acid ceramidase ASAH-1 disrupts PLM neurite development, producing a hook phenotype (Fig. 1a). This defect is observed in ∼30% of larval stage 1 (L1) animals but was no longer detectable in larval stage 4 (L4) animals (Fig. 1b). This suggests that developmental mechanisms resolve the early PLM neurite defects caused by *asah-1* loss. To characterize the temporal dynamics of this phenotype, we analyzed PLM neurite morphology at 0, 2, 4, 6, 8, and 16h PH. Using two independent *asah-1* deletion mutants (*tm495* and *ve779*), we observed that PLM defects peaked at 4h PH and were fully resolved by 16h PH (Fig. 1c).

At 4h PH, *asah-1* mutant animals exhibiting PLM hook defects also showed increased PLM neurite length, reduced body length, and thus an elevated neurite-to-body length ratio (Fig. S1a–c). In contrast, *asah-1* mutants without PLM hooks displayed no significant changes in neurite length, body length, or neurite-to-body length ratio (Fig. S1d–f). By 16h PH, all *asah-1* mutant larvae exhibited increased neurite and body lengths compared with wild type, while the neurite-to-body length ratio had returned to wild-type levels (Fig. S1g–i). Overall, the transient increase in the PLM neurite-to-body length ratio at 4h PH, followed by normalization at 16h PH, coincides with the timing at which PLM defects peak and subsequently resolve.

We next asked whether loss of *asah-2*, the *asah-1* paralog, affects PLM development. Using CRISPR-Cas9, we generated the *asah-2(rp182)* deletion allele, which removes exons 2–4 (Fig. S2a). We found that *asah-2* loss did not cause PLM developmental defects and the *asah-1(tm495); asah-2(rp182)* double mutant showed PLM defect penetrance similar to *asah-1(tm495)* animals (Fig. S2b).

### Elevated sphingomyelin causes early PLM neurite defects

ASAH-1 hydrolyzes ceramide to sphingosine (Fig. 2a). ASAH-1 loss therefore can cause accumulation of ceramides, and potentially increased levels of other sphingolipids, such as sphingomyelin. Conversely, sphingosine levels are likely reduced, along with its downstream product sphingosine-1-phosphate (S1P). To determine which sphingolipid controls PLM neurite development, we individually disrupted key sphingolipid biosynthesis enzymes and examined PLM neurite morphology during the L1 stage (Fig. 2 and Fig. S2)

**Figure 2.**
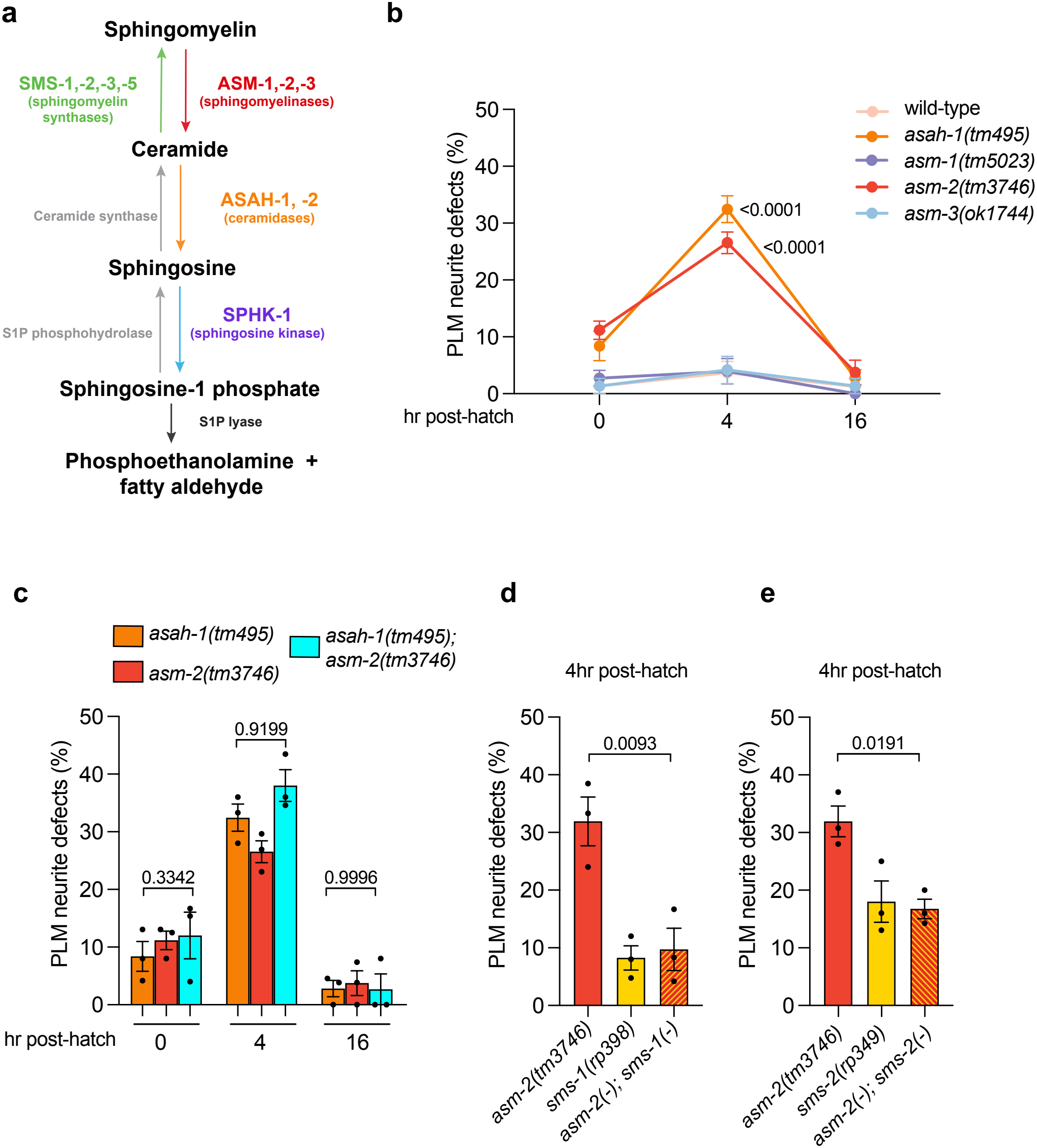
Elevated sphingomyelin causes transient neurite defects. **a**, *C. elegans* orthologues of de novo and salvage sphingolipid pathway components. Sphingolipid metabolic enzymes and sphingolipid intermediates are shown. **b**, Quantification of PLM neurite defects at 0, 4 and 16h PH of wild-type, *asah-1(tm495)*, *asm-1(tm5023)*, *asm-2(tm3746)* and *asm-3(ok1744)* animals. **c**, Quantification of PLM neurite defects at 0, 4 and 16h PH of *asah-1(tm495)*, *asm-2(tm3746)* and *asm-2(tm3746); asah-1(tm495)* animals. **d**-**e**, Quantification of PLM neurite defects at 4h PH of *asm-2(tm3746)*, and *asm-2(tm3746)* in combination with *sms-1(rp398)* (**d**) or *sms-2(rp349)* (**e**) animals. *P* values were determined using a one-way analysis of variance (ANOVA). Error bars indicate the s.e.m. Source data are provided.

Sphingosine kinases (e.g. SPHK-1) phosphorylate sphingosine to generate S1P (Fig. 2A). We found that SPHK-1 loss did not cause PLM neurite defects, and the *sphk-1(ok1709); asah-1(tm495)* double mutant exhibited a similar penetrance of PLM defects *asah-1(tm495)* animals (Fig. S2c), revealing that S1P levels do not affect early PLM neurite development.

We next examined PLM neurite development in genetic mutants of sphingomyelinases (ASM-1, ASM-2, and ASM-3), which convert sphingomyelin into ceramide – the ASAH-1 substrate (Fig. 2a-b). We found that loss of *asm-2*, but not *asm-1* or *asm-3*, phenocopied the PLM neurite defects observed in *asah-1* mutant animals (Fig. 2b). Double and triple mutant combinations of *asm-1*, *asm-2* and *asm-3* exhibited non-additive PLM neurite defects at 4h PH compared to the *asm-2* single mutant (Fig. S2d), suggesting that ASM-2 is the key enzyme acting upstream of ASAH-1. However, the *asm-1(tm5023); asm-3(ok1744)* double mutant phenocopied ASM-2 loss suggesting that lowering overall sphingomyelinase activity can impact PLM neurite development (Fig. S2d).

Focussing in ASM-2 function, we found that *asah-1(tm495); asm-2(tm3746)* double mutants displayed PLM defects with penetrance comparable to either single mutant (Fig. 2c), indicating that *asah-1* and *asm-2* act in the same genetic pathway to regulate PLM neurite development. This genetic analysis suggests that elevated sphingomyelin, rather than reduced ceramide, causes the PLM defects. To validate this assertion, we found that reducing sphingomyelin synthase expression (*sms-1* or *sms-2* loss) in the *asm-2* mutant background suppressed PLM neurite defects (Fig. 2d-e). Collectively, these data suggest that control of sphingomyelin levels is important for early PLM neurite development.

### ASAH-1 and ASM-2 control PLM neurite development from the intestine

Although sphingolipid metabolic enzymes are expressed in neurons, including the PLMs^15^, we wondered whether the PLM neurite defects caused by ASAH-1 and ASM-2 loss are due to autonomous or non-autonomous sphingolipid dysregulation. This is especially important as our previous study revealed that *asah-1* is highly expressed in the intestine^16^. To identify where *asah-1* acts to regulate PLM neurite development, we reintroduced a single copy of *asah-1* cDNA into *asah-1(tm495)* animals using tissue-specific promoters (Fig. 3a). These included the endogenous *asah-1* promoter (intestinal expression), an intestine-specific promoter (*ges-1*), a hypodermal-specific promoter (*dpy-7*), and a mechanosensory neuron-specific promoter (*mec-4*)^16–18^. We found that *asah-1* expression driven by the endogenous or intestine-specific promoters rescued PLM neurite defects in *asah-1(tm495)* animals at 4h PH, whereas expression in the hypodermis or mechanosensory neurons had no detectable effect (Fig. 3a). Together, these results show that *asah-1* acts in the intestine to regulate early PLM neurite development. To ask whether ASM-2 also controls PLM neurite development from the intestine, we overexpressed *asm-2* cDNA using the intestinal *ges-1* promoter in *asm-2(tm3746)* animals. Intestinal *asm-2* overexpression rescued PLM defects at 4h PH across two independent transgenic lines (Fig. 3b). To independently assess whether elevating sphingomyelin levels in the intestine affects neurite development we overexpressed *sms-1* in the intestine of wild-type animals using the *ges-1* promoter. We found that overexpressing SMS-1 in the intestine induced PLM neurite defects at 4h PH but importantly not in their non-transgenic siblings (Fig. 3c). Further, PLM neurite defects caused by intestinal SMS-1 overexpression were not detectable at 16h PH, supporting the presence of a mechanism in L1 larvae that resolves neurite defects caused by disrupted sphingomyelin homeostasis.

**Figure 3.**
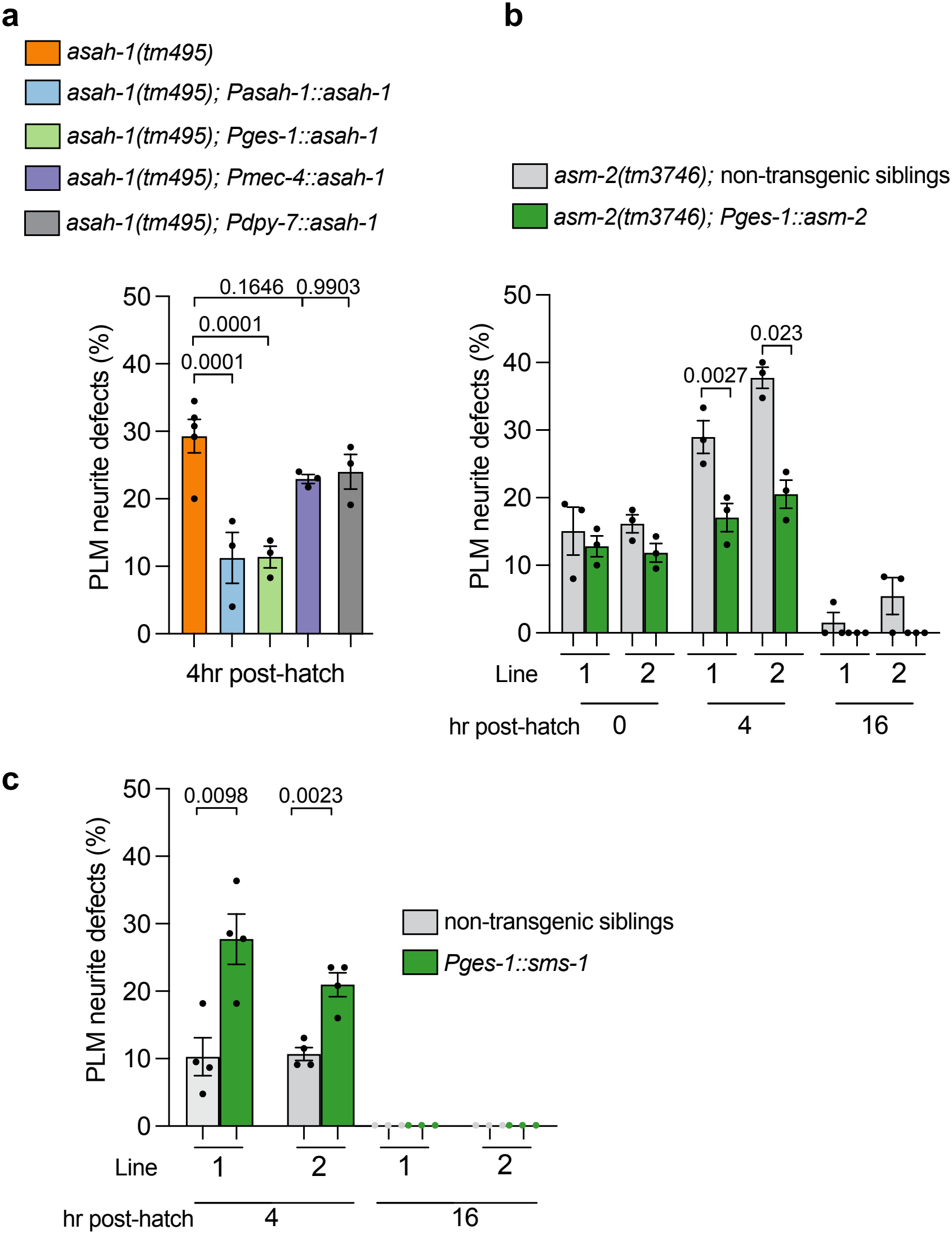
Intestinal sphingolipid metabolism controls early neurite development. **a**, Quantification of PLM neurite defects at 4h PH of *asah-1(tm495)* animals, and *asah-1(tm495)* animals expressing a single-copy of *asah-1* cDNA controlled the endogenous (*asah-1*), intestinal (*ges-1*), PLM neuron *(mec-4*) or hypodermal (*dpy-7*) promoters. **b**, Quantification of PLM neurite defects at 0, 4 and 16h PH of *asm-2(tm3746)* animals, and *asm-2(tm3746)* animals transgenically expressing *asm-2* cDNA in the intestine (*ges-1* promoter). Two independent transgenic lines (nos. 1 and 2) were analysed. Green bars = *Pges-1::asm-2*; grey bars = transgenic siblings. **c**, Quantification of PLM neurite defects at 4 and 16h PH in wild-type animals overexpressing *sms-1* cDNA in the intestine (*ges-1* promoter). Two independent transgenic lines (nos. 1 and 2) were analysed. Green bars = *Pges-1::sms-1*; grey bars = transgenic siblings. *P* values were determined using a one-way analysis of variance (ANOVA). Error bars indicate the s.e.m. Source data are provided.

Taken together, these results reveal that the sphingolipid regulatory enzymes ASAH-1, ASM-2 and SMS-1 act non–cell autonomously in the intestine to regulate PLM neurite development. The physical proximity of the intestine and PLM neurons, as shown by electron microscopy^14^, supports the potential transfer of intestinal sphingolipids to control neurite development.

### Neurite defects induced by sphingolipid dysregulation require coupling of the PLM neurite to the extracellular matrix

To elucidate the underlying mechanism underpinning the early PLM neurite defects caused by sphingolipid dysregulation, we employed a candidate gene approach to identify genetic modifiers of this phenotype. We focused first on genes known to regulate PLM neurite structure, function and interactions with the extracellular environment.

In the *C. elegans* mechanosensory neurons, two extracellular proteins, MEC-1 and MEC-9, and a collagen MEC-5, form a specialized ECM complex that surrounds the neuron^13,19^. This complex is essential for the proper function and localization of the DEG/ENaC mechanotransduction channel, which comprises MEC-4, MEC-6, and MEC-10^20–22^. Linking the DEG/ENaC channel to the underlying microtubules (α-tubulin - MEC-12 and β-tubulin - MEC-7), is the MEC-2/stomatin membrane-associated scaffolding protein (Fig. 4a)^8,23–25^. We examined PLM neurite morphology at 4h PH in available mutants for these genes independently and in the *asah-1(tm495)* background.

**Figure 4.**
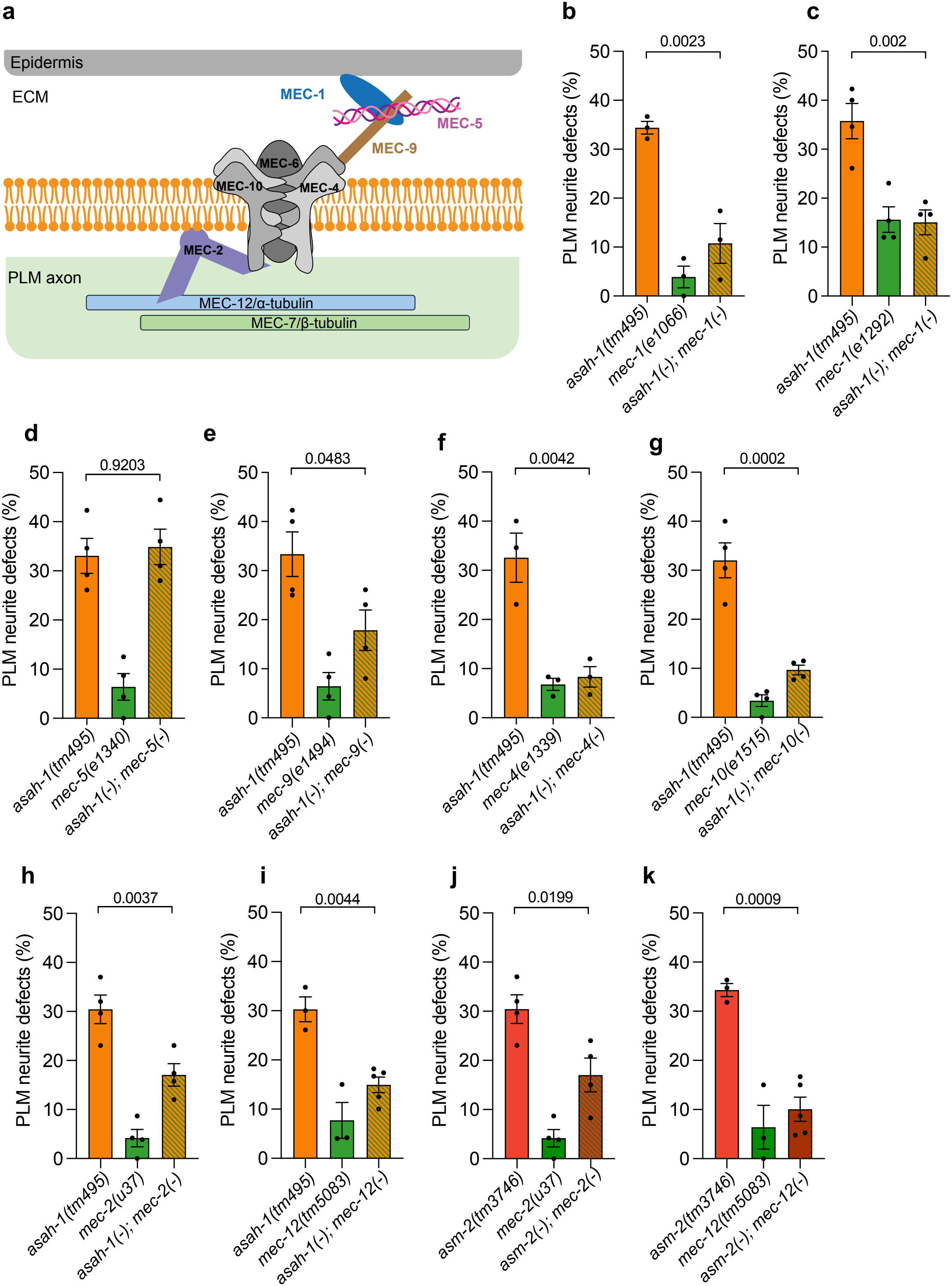
Transient neurite defects caused by sphingolipid dysregulation are reduced when ECM-neurite connectivity is disrupted. **a**, Schematic of extracellular matrix (MEC-1, MEC-5 and MEC-9) connectivity with the mechanosensitive DEG/ENaC channel components (MEC-4, MEC-6, MEC-10), the MEC-2 membrane-scaffolding protein, and PLM microtubules (MEC-12 α-tubulin and MEC-7 β-tubulin). **b**-**i**, Quantification of PLM neurite defects at 4h PH of *asah-1(tm495)* animals, and *asah-1(tm495)* animals in combination with *mec-1(e1066)* (**b**), *mec-1(e1292)* (**c**), *mec-5(e1340)* (**d**), *mec-9(e1494)* (**e**), *mec-4(e1399)* (**f**), *mec-10(e1515)* (**g**), *mec-2(u37)* (**h**) and *mec-12(tm5083)* (**i**). **j**-**k**, Quantification of PLM neurite defects at 4h PH of *asm-2(tm3746)* animals, and *asm-2(tm3746)* animals in combination with *mec-2(u37)* (**j**) and *mec-12(tm5083)* (**k**). *P* values were determined using a one-way analysis of variance (ANOVA). Error bars indicate the s.e.m. Source data are provided.

We found that single mutants for any of these genes exhibited wild-type PLM neurite morphology at the L1 stage (4h PH), revealing that the ECM-PLM connectivity is dispensable for early neurite development (Fig. 4). However, loss of ECM proteins (MEC-1 and MEC-9), DEG/ENaC channel proteins (MEC-4 and MEC-10), membrane-associated scaffolding protein (MEC-2), and tubulin (MEC-12) suppressed PLM neurite defects in *asah-1(tm495)* L1 larvae (4h PH) (Fig. 4). In contrast, loss of the collagen (MEC-5) had no effect (Fig. 4d). We also introduced the *mec-2(u37)* and *mec-12(tm5083)* mutants into *asm-2(tm3746)* animals and found that the PLM neurite defects at 4h PH were also suppressed (Fig. 4j-k). Together, this genetic analysis suggests that for PLM neurite defects caused by dysregulated intestinal sphingolipids to form, they require an intact connection between the ECM and PLM neurite.

### Intestinal sphingolipid metabolism disrupts MEC-2 spatial organization

We have shown that loss of ECM and mechanotransduction channel proteins inhibit PLM neurite defects caused by disrupted sphingolipid metabolism (Fig. 4). We thus hypothesised that the early PLM neurite defects in sphingolipid-defective animals are caused by disrupted organisation of ECM-channel protein complex. To investigate this, we focussed on MEC-2, a key cholesterol-binding scaffolding protein that links the mechanotransduction channel to the PLM microtubules^23^, as previous studies have shown that mammalian MEC-2 orthologs interact with sphingolipid-rich lipid rafts^26,27^. MEC-2 forms discrete puncta along the PLM neurite that transition between liquid and solid states to enable transport and mechanotransduction, respectively^11^. We used transgenic animals expressing a single copy of mCherry-labelled MEC-2 in the PLM neurons (using the *mec-18* promoter) to assess MEC-2 puncta number and interpunctum interval (IPI) as a measure for their neurite distribution (Fig. 5)^11^. At 4h PH, we found that animals lacking ASM-2 have more MEC-2 puncta and a smaller IPI compared to control animals (Fig. 5a-f). This suggests that disrupted sphingolipid metabolism interferes with MEC-2 organisation in the PLM neurites. Remarkably, at 16h PH, when the PLM neurite defects are resolved (Fig. 1), the MEC-2 number and IPI of *asm-2* mutant animals are indistinguishable from controls (Fig. 5g-j). The increased number of MEC-2-mCherry puncta in *asm-2(tm3746)* animals could be due to increased overall MEC-2 expression in the PLM neurites driven by the *mec-18* promoter. However, we found that expression of a *Pmec-18::GFP* transgene^28^ in *asm-2(tm3746)* animals is indistinguishable from controls (Fig. S3).

**Figure 5.**
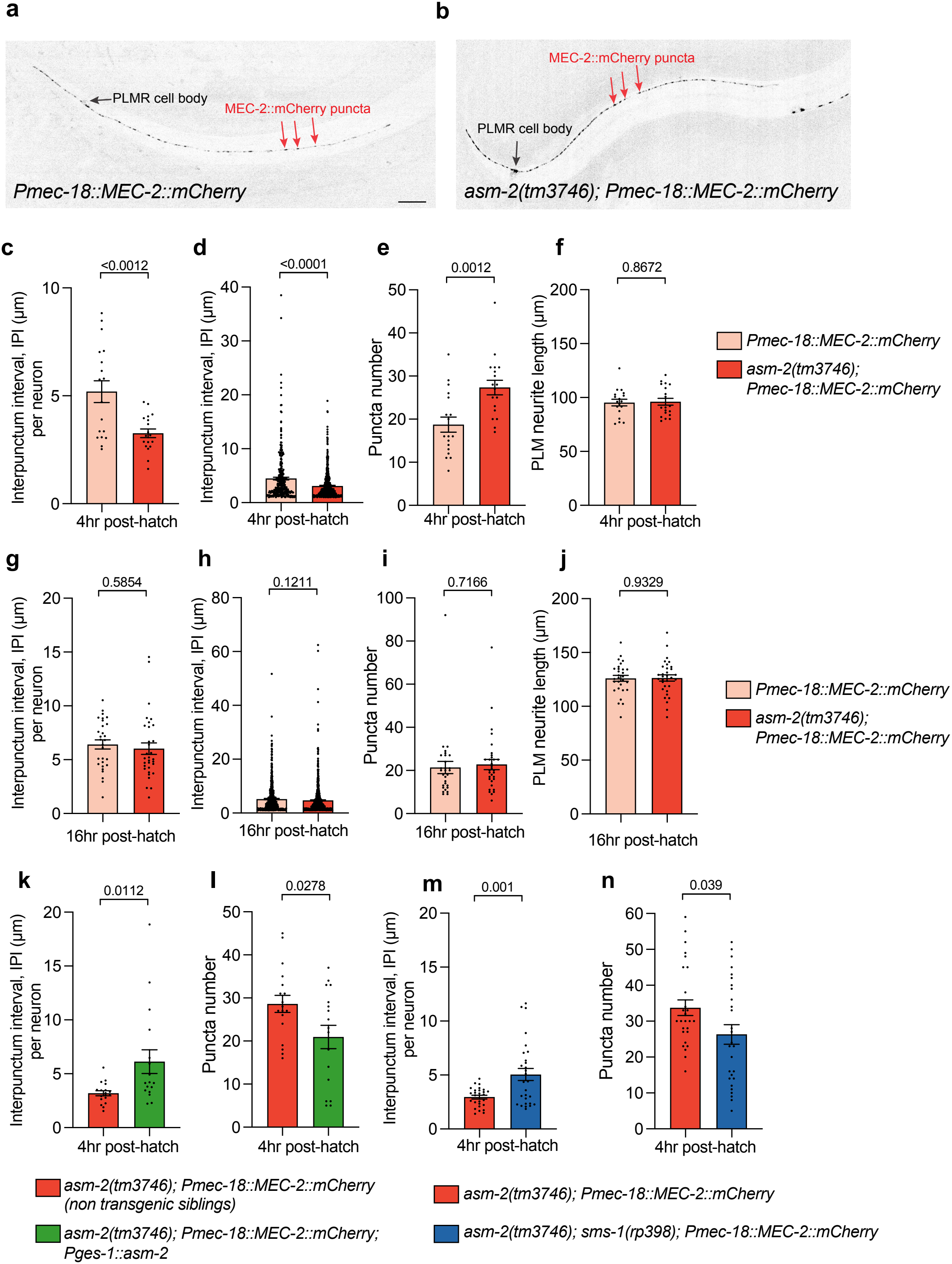
Intestinal ASM-2 controls MEC-2/stomatin spatial organisation in the PLM neurite. **a-b**, Fluorescent micrographs of *Pmec-18::MEC-2::mCherry* in wild-type (**a**) and *asm-2(tm3746)* (**b**) animals. Scale bar, 10 μm. **c**-**f**, Quantification of *MEC-2::mCherry* puncta in wild-type and *asm-2(tm3746)* animals at 4h PH. (**c**) Interpunctum interval per neuron (μm), (**d**) interpunctum interval (μm), (**e**) puncta number, and (**f**) PLM neurite length (μm). **g**-**j**, Quantification of *MEC-2::mCherry* puncta in wild-type and *asm-2(tm3746)* animals at 16h PH. (**g**) Interpunctum interval per neuron (μm), (**h**) interpunctum interval (μm), (**i**) puncta number, and (**j**) PLM neurite length (μm). **k**-**l**, Quantification of *MEC-2::mCherry* puncta in *asm-2(tm3746)* animals and *asm-2(tm3746)* animals transgenically expressing *asm-2* cDNA in the intestine (*ges-1* promoter) at 4h PH. (**k**) Interpunctum interval per neuron, (**l**) puncta number. Green bars = *Pges-1::asm-2*; red bars = non-transgenic siblings. **m**-**n**, Quantification of *MEC-2::mCherry* puncta in *asm-2(tm3746)* animals and *asm-2(tm3746)*; *sms-1(rp398)* animals at 4h PH. (**m**) Interpunctum interval per neuron, (**n**) puncta number. *P* values were determined using a one-way analysis of variance (ANOVA). Error bars indicate the s.e.m. Source data are provided.

We have shown that ASM-2 acts from the intestine to control early PLM neurite development (Fig. 3). We found that expressing ASM-2 in the intestine also restores the MEC-2 puncta number and IPI of *asm-2(tm3746)* animals to control levels at 4h PH (Fig. 5k-l). Finally, we asked whether reducing sphingomyelin synthesis by introducing the *sms-1(rp398)* mutation into *asm-2(tm3746)* animals could reverse the MEC-2-mCherry puncta phenotypes. We found that the increased number and reduced IPI of MEC-2-mCherry puncta in *asm-2(tm3746)* animals are reversed by loss of SMS-1 (Fig. 5m-n). Together, these data highlight the importance of intestinal sphingomyelin for the dynamics of MEC-2 condensates during early PLM neurite development.

### Disrupted MEC-2 organisation causes PLM neurite defects

A previous study revealed that UNC-89, a titin/obscurin homolog, interacts with MEC-2 to regulate interpunctum distribution^11^. Specifically, *unc-89(mir32)* animals in which UNC-89 is removed from the nervous system causes a smaller IPI in the PLM neurites, as we have also shown in *asm-2(tm3746)* animals^11^. Thus, to independently assess the relationship between MEC-2 organisation and early neurite development, we examined PLM neurite morphology at 4h PH in *unc-89(mir32)* animals. We observed similar PLM neurite defects in *unc-89(mir32)* animals to when sphingolipid metabolism is disrupted, and the defects were resolved at 16h PH (Fig. S4). These data suggest that early PLM neurite development requires correct spacing of MEC-2 condensates. The increased number and dense packing of MEC-2 puncta caused by dysregulated intestinal sphingolipid metabolism may cause subtle defects in PLM neurite transport and/or signalling leading to transient outgrowth defects.

### The SAX-2/Fry kinase scaffold is required to correct transient PLM neurite defects

The PLM neurite defects caused by dysregulated intestinal sphingolipid metabolism are resolved between 4h and 16h PH. This suggests that mechanisms exist to correct these neurite defects during early larval development. To better understand this phenomenon, we examined PLM neurite morphology in mutants of previously identified PLM neurite guidance regulators during early larval development.

RPM-1, an E3 ubiquitin ligase, is a key regulator of neurite termination of many *C. elegans* neurons, including the PLMs^29^. Unlike loss of ASAH-1, at 4h PH, *rpm-1(ok364)* loss-of-function animals do not exhibit PLM neurite defects but by 16h PH exhibit a PLM neurite hook phenotype (Fig. S5). Further, *rpm-1(ok364); asah-1(tm495)* animals exhibit the *rpm-1(ok364)* PLM neurite phenotype at 16h PH suggesting that RPM-1 functions in a distinct temporal window (Fig. S5).

The SAX-1/NDR kinase and its conserved interactor SAX-2/Fry control the maintenance and stabilization of neuronal morphology^6,30,31^. A previous study showed that SAX-1 and SAX-2 inhibit PLM neurite outgrowth, with loss-of-function mutants causing PLM neurite overextension^6^. The phenotypic expressivity of PLM overextension caused by SAX-1 loss is less severe than SAX-2 suggesting that SAX-1 may function in parallel with another factor^6^. Further, SAX-2 overexpression inhibits PLM neurite outgrowth, confirming the critical role of SAX-2 in guiding these neurites^6^.

In the *sax-1(ky491)* presumptive null mutant, we observed PLM neurite defects at 4h PH that were resolved by 16h PH (Fig. 6a). In *asah-1(tm495); sax-1(ky491)* animals, the penetrance of PLM neurite defects at 4h PH are additive when compared to the *asah-1(tm495)* mutant, suggesting that these genes act in parallel pathways to control early PLM neurite development (Fig. 6a). Nonetheless, these neurite defects were also resolved by 16h PH (Fig. 6a), suggesting that SAX-1 is not required for resolving PLM neurite guidance defects.

**Figure 6.**
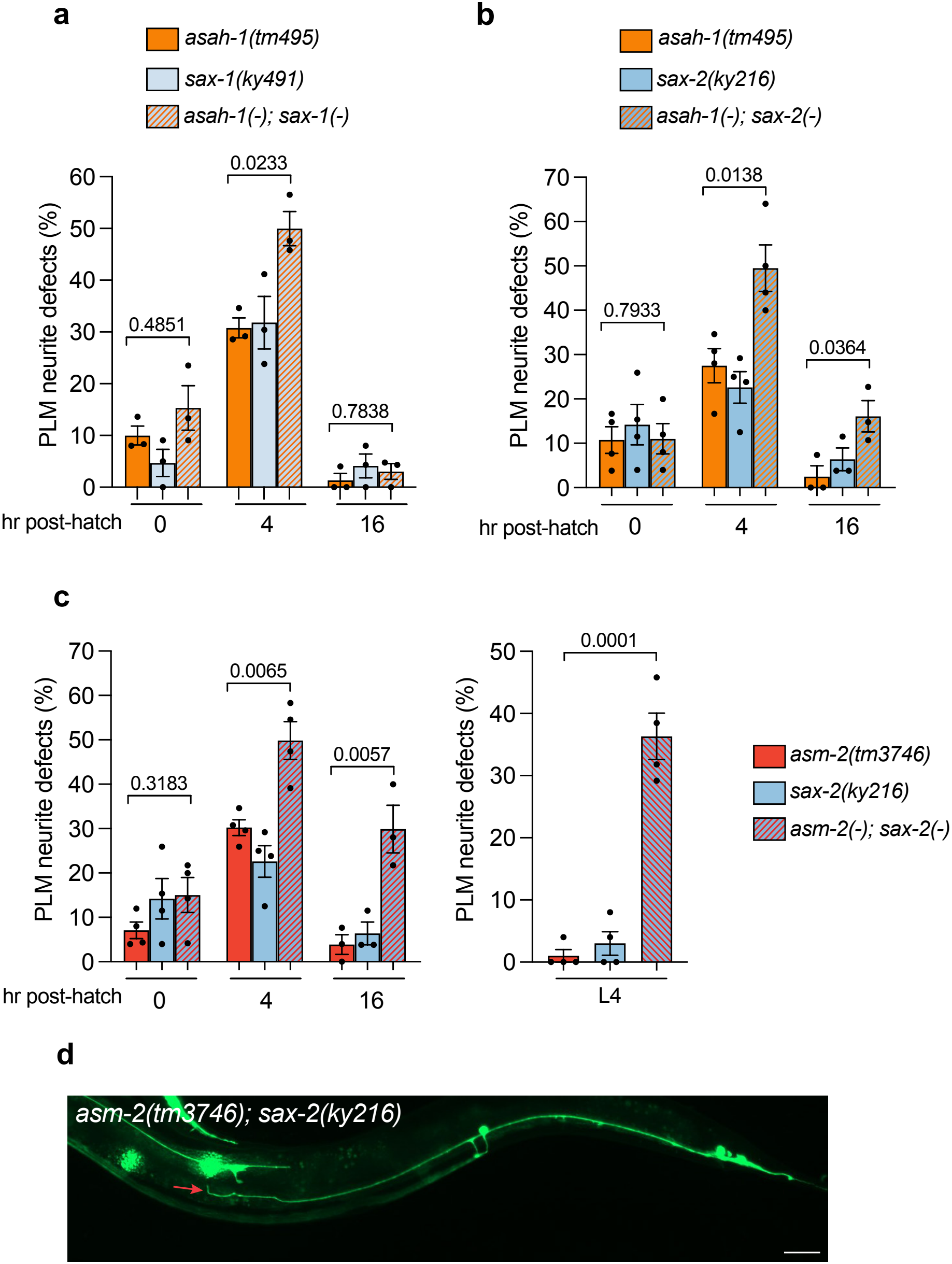
SAX-2/Fry is required for resolving neurite developmental defects caused by intestinal sphingolipid dysregulation. **a**, Quantification of PLM neurite defects at 0, 4 and 16h PH of *asah-1(tm495)*, *sax-1(ky491)*, and *asah-1(tm495)*; *sax-1(ky491)* animals. **b**, Quantification of PLM neurite defects at 0, 4 and 16h PH of *asah-1(tm495)*, *sax-2(ky216)*, and *asah-1(tm495)*; *sax-2(ky216)* animals. **c**, Quantification of PLM neurite defects at 0, 4 and 16h PH (left) and L4 larvae (right) of *asm-2(tm3746)*, *sax-2(ky216)*, and *asm-2(tm3746)*; *sax-2(ky216)* animals. **d**, Fluorescent micrograph of a PLML neurite in an *asm-2(tm3746)*; *sax-2(ky216)* L4 larva. Red arrow = neurite hook. Left lateral view, anterior to the left. Scale bar, 25 μm. *P* values were determined using a one-way analysis of variance (ANOVA). Error bars indicate the s.e.m. Source data are provided.

In the *sax-2(ky216)* presumptive null mutant, we also observed PLM neurite defects at 4h PH that were resolved by 16h PH (Fig. 6b). In *asah-1(tm495); sax-2(ky216)* animals, the penetrance of PLM neurite defects at 4h PH are also additive when compared to the *asah-1(tm495)* mutant, suggesting that these genes act in parallel pathways to control early PLM neurite development (Fig. 6b). Interestingly, the neurite defects of *asah-1(tm495); sax-2(ky216)* animals were not fully resolved by 16h PH (Fig. 6b). This suggests that SAX-2 is required to resolve PLM neurite guidance defects caused by sphingolipid disruption. To validate this finding, we examined the effect of SAX-2 loss in *asm-2(tm3746)* animals. Again, the penetrance of PLM neurite defects in *asm-2(tm3746); sax-2(ky216)* animals were additive when compared to the *asm-2(tm3746)* mutant (Fig. 6c). Further, the PLM neurite defects were not resolved at 16h PH or in L4 larvae (Fig. 6c-d). Together, these data reveal that SAX-2/Fry function is required to resolve early PLM neurite guidance defects caused by sphingolipid dysregulation.

As neurite defects are unresolved in animals with combined sphingolipid disruption and SAX-2/Fry loss, we wondered whether this had long-term consequences for PLM neurite health. A previous study showed that the PLM neurites in wild-type adults exhibit progressive age-associated morphological changes such as bubble-like lesions, wavy appearance and ectopic branching (Fig. 7a)^32^. We thus examined whether sphingolipid and SAX-2/Fry disruption affects PLM neurite morphology in adults (Fig. 7b-e). In 2-day old adults, ASM-2 loss had no detectable effect of PLM neurite morphology, whereas SAX-2 loss exhibited minor neurite morphology changes and branches compared to wild type (Fig. 7b-c). We observed however that loss of both ASM-2 and SAX-2 caused a dramatic enhancement of PLM morphology changes and neurite branches (Fig. 7b-c). Remarkably, when we examined 4-day old adults, the PLM neurites of *asm-2(tm3746); sax-2(ky216)* animals exhibited extensive networks of supernumerary branches that were not observed in wild-type, *asm-2(tm3746)* or *sax-2(ky216)* animals (Fig. 7d-e). This suggests that the dual challenge of SAX-2 loss and sphingolipid disruption causes premature aging of the PLM neurites.

**Figure 7.**
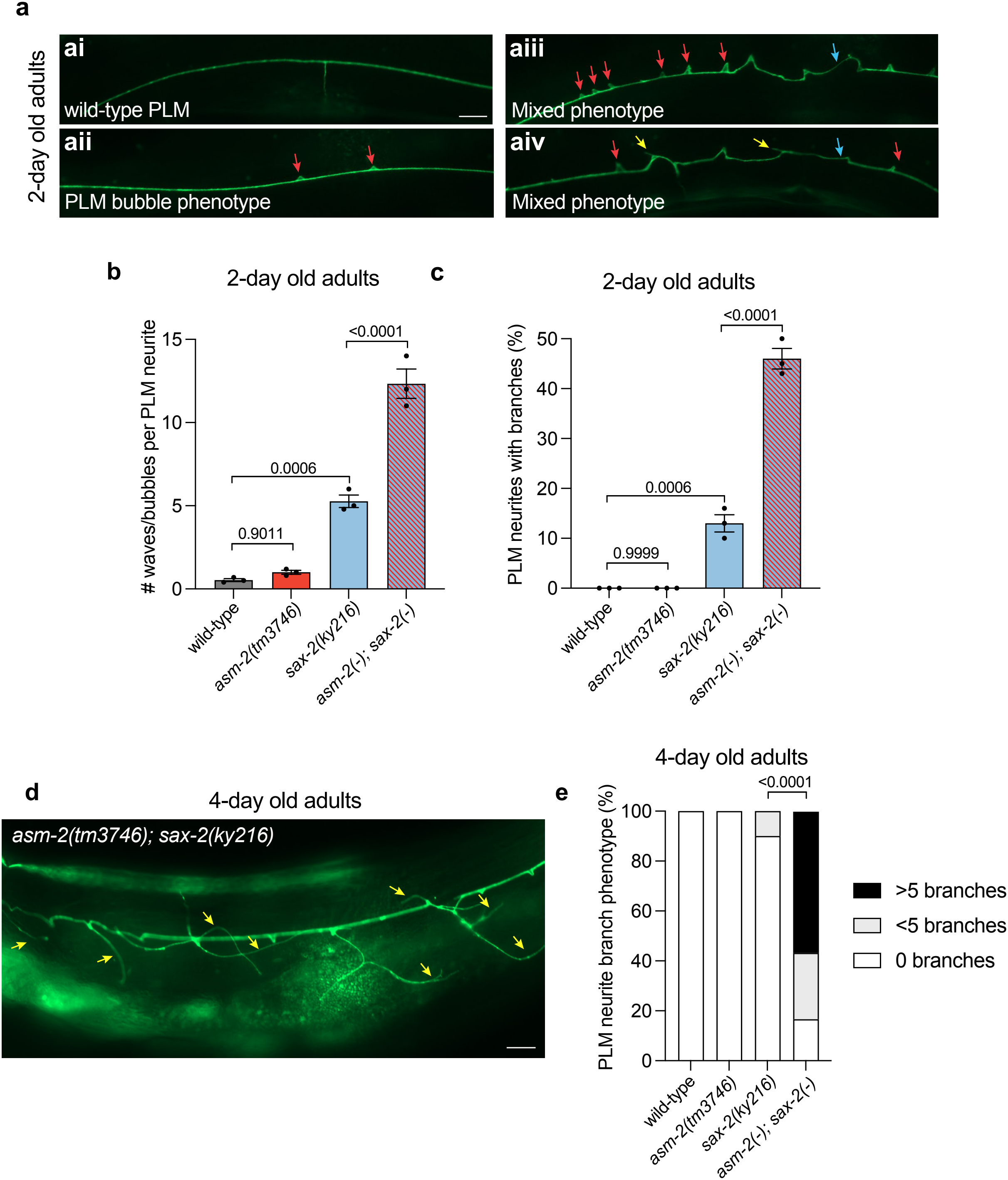
Simultaneous disruption of SAX-2/Fry and sphingolipid homeostasis causes premature neurite aging. **a**, Fluorescent micrographs of PLM neurite phenotypes in 2-day old adult animals expressing the *Pmec-4::gfp* transgene (*zdIs5*). **ai** = wild-type anatomy; **aii** = neurite bubble phenotype**, aiii** and **aiv** = mixed phenotype. Red arrows = neurite bubbles; blue arrows = neurite waves; yellow arrows = neurite branches. Left lateral view, anterior to the left. Scale bar, 25 μm. **b**-**c**, Quantification of PLM neurite phenotypes in 2-day old adult wild-type, *asm-2(tm3746)*, *sax-2(ky216)* and *asm-2(tm3746)*; *sax-2(ky216)* animals. Number of waves/bubbles per PLM neurite (**b**) and percentage of neurites with branches (**c**). **d**, Fluorescent micrograph of a PLM neurite branching in a 4-day old adult *asm-2(tm3746)*; *sax-2(ky216)* animal expressing the *Pmec-4::gfp* transgene (*zdIs5*). Yellow arrows = neurite branches. Left lateral view, anterior to the left. Scale bar, 25 μm. **e**, Quantification of PLM neurite branching in 4-day old adult wild-type, *asm-2(tm3746)*, *sax-2(ky216)* and *asm-2(tm3746)*; *sax-2(ky216)* animals. *P* values were determined using a one-way analysis of variance (ANOVA). Error bars indicate the s.e.m. Source data are provided.

## DISCUSSION

Here we show that intestinal sphingolipid homeostasis is required for early neurite guidance of the PLM mechanosensory neurons in *C. elegans*. Disrupting expression of ASAH-1, an acid ceramidase, or ASM-2, an acid sphingomyelinase causes PLM neurite hooks during early larval development that are resolved within hours. Our genetic analyses identify elevated intestinal sphingomyelin as a key driver of these transient PLM neurite defects. Dysregulated intestinal sphingomyelin homeostasis increases the number and density of MEC-2/stomatin, a membrane-associated scaffolding protein that forms condensates in the PLM neurite. MEC-2/stomatin connects the neurite microtubules, the DEG/ENaC mechanosensory channel and the extracellular matrix. We found that increased MEC-2/stomatin density is sufficient to cause transient PLM neurite defects and that these defects are suppressed when the connection between the PLM microtubules and extracellular matrix is disrupted. As MEC-2/stomatin binds cholesterol and can localize in sphingolipid-rich lipid rafts, these findings suggest that overcrowding of MEC-2 condensates has a transient detrimental effect on PLM membrane stiffness and/or neurite transport. We further discovered that SAX-2, the *C. elegans* ortholog of mammalian FRY, is required for resolving the transient PLM axon defects caused by dysregulated sphingolipid homeostasis. In animals lacking SAX-2, PLM neurite defects caused disrupted intestinal sphingolipid homeostasis are retained throughout larval development. Remarkably, PLM neurites of animals lacking SAX-2 and ASM-2 also exhibit a premature aging phenotype where manifold aging-associated branches are observed. This suggests that metabolic vulnerability (e.g. sphingolipid disequilibrium) can provoke auxiliary detrimental mis-wiring phenotypes in certain genetic backgrounds.

How could MEC-2 overcrowding cause transient neurite pathfinding defects? A previous study showed that MEC-2 is present in two populations with distinct material properties^11^. Solid-like, immobile MEC-2 condensates are present throughout mechanosensory neurites to facilitate mechanotransduction^11^. In addition, liquid-like mobile MEC-2 condensates are observed close to the cell body, which can be trafficked along neurites to facilitate transport^11^. The number of MEC-2 puncta increases with age to populate the growing neurite and to direct distal transport^11^. MEC-2 directly binds to cholesterol^9^ which, along with sphingomyelin, is a major constituent of lipid rafts. Elevated sphingomyelin in the PLM neurite may thus affect lipid raft organization and membrane biophysics that lowers the saturation concentration required to drive MEC-2 condensate nucleation. This may negatively subtly affect neurite transport, guidance receptor signalling or membrane stiffness and thus cause the transient PLM neurite defects observed in animals with dysregulated intestinal sphingomyelin homeostasis. During early larval development (0-3h PH) the PLM neurite undergoes a rapid growth phase that is prior to its embedment in the hypodermis^13^, and thus the neurite may be more susceptible to perturbations in guidance signalling. From 5h PH onwards, PLM neurite growth slows which may enable corrections of these errors. Supporting this hypothesis, the PLM neurite defects induced by disrupted intestinal sphingomyelin homeostasis persist in *sax-2* mutant animals, which fail to slow PLM neurite growth^6^.

We have shown that disrupting sphingolipid homeostasis in the *C. elegans* intestine adversely affects early PLM neurite outgrowth. Electron micrograph reconstructions reveal that the PLM neurite is in close proximity to the intestine during early larval development^14^ suggesting that sphingomyelin is transported between these tissues. In future studies, it will be interesting to dissect the route and mechanisms of gut-to-neuron sphingolipid transport.

We found that SAX-2/Fry loss or disrupted sphingolipid homeostasis has minimal effect on PLM neurite morphology in early adulthood. However, when these genetic and metabolic perturbations are combined, they trigger the emergence of extensive neurite branching networks, a phenotype associated with advanced aging^32^. This suggests that metabolic instability increases vulnerability of the nervous system to genetic mutations that alone do not engender detectable deficits. In humans, higher plasma sphingomyelin is associated with faster cognitive decline^33^, supporting the importance of sphingolipid homeostasis for brain health. Further, *de novo* variants of human *FRYL*, a SAX-2 ortholog, have recently been associated with neurological defects^34^. However, it remains unclear whether dietary and/or metabolic dysfunction enhances the impact of these mutations.

Together, our findings suggest that metabolic and gut dysfunction can interact with pre-existing genetic mutations to precipitate age-dependent neuronal defects, providing a framework for understanding how metabolic state regulates neuronal health during aging.

## ACKNOWLEDGEMENTS

We thank members of the Pocock laboratory for comments on the manuscript. Some strains used in this study were provided by the *Caenorhabditis* Genetics Center, which is funded by NIH Office of Research and Infrastructure Programs (P40 OD10440) and the National BioResource Project (NBRP) Japan. This work was supported by the following funding: National Health and Medical Research Council grants GNT1105374, GNT1137645 and GNT2000766 (RP).

## AUTHOR CONTRIBUTIONS

Conceptualization: WW, RP; Methodology: WW, RP; Investigation: WW, XG, RK, RP; Visualization: WW, XG, RK, RP; Funding acquisition: RP; Project administration: WW, RP; Supervision: WW, RP; Writing – original draft: RP; Writing – review & editing: WW, XG, RK, RP.

## DATA AND MATERIALS AVAILABLITY

All data is available in the main text or supplementary materials. In addition, Source Data are provided with this paper in Table S2. There are no accession codes, unique identifiers, or weblinks in our study and no restrictions on data availability. Materials will be available upon request from the Pocock laboratory.

## Methods

### *C. elegans* strains and culture

*C. elegans* hermaphrodites were maintained according to standard protocols at 20°C on nematode growth medium (NGM) plates with *Escherichia coli* (OP50) bacteria as a food source. The wild-type strain used was Bristol, N2. Mutant strains were backcrossed to N2 a minimum of three times and the animals were well-fed for at least two generations before performing experiments. A list of the strains and transgenes used in this study is provided in Table S1.

### *C. elegans* transgenic strain and single copy rescue strain generation

Reporter gene constructs were generated by PCR amplifying DNA elements and cloning expression vectors. The constructs were injected into young adult hermaphrodites using standard methods.

#### *Pges-1::asm-2* cDNA overexpression construct

*asm-2* complementary DNA (1,857 bp) was amplified from a *C. elegans* cDNA library with forward (5′-AGGACCCTTGGCTAGCATGCAGCAGCCTCTCATT -3′) and reverse (5′-GATATCAATACCATGGCTATTTTGTTAAATGATCACAGAAA -3′) oligonucleotides incorporating *NheI-NcoI* restriction sites. The *Pges-1::asah-1* cDNA plasmid was digested using *NheI-NcoI* to remove the *asah-1* cDNA and the *asm-2* cDNA was inserted using the In-Fusion HD Cloning Kit (Takara Bio). The resultant *Pges-1::asm-2 cDNA* plasmid was injected at 10ng/μl, with 5ng/ul *Pmyo-2::mCherry* into *asm-2(tm3746); zdIs5* animals.

#### *Pges-1::asah-1 cDNA* single copy rescue construct

*asah-1* complementary DNA (1,182 bp) was amplified from a *C. elegans* cDNA library with forward (5′-TTCAGATCGATATCGATATGCTCCGAGAATTGTCGG -3′) and reverse (5′-GCATTTATCTTAGCCGGCCTACCATGGATAGCATTCTCCCGG -3′) oligonucleotides incorporating *ClaI-NaeI* restriction sites. The *Pges-1-GFP-C1-H2B-SEC* plasmid was digested using *ClaI-NaeI* and the *asah-1* cDNA was inserted using the In-Fusion HD Cloning Kit (Takara Bio) to replace the *GFP-C1-H2B* sequence. The resultant *Pges-1::asah-1 cDNA* single copy (SEC)^35^ plasmid was injected at 10ng/μl, with 50ng/μl pCFJ2474 (Cas9 expression), 50ng/μl pJW1882 (ttTi4348 targeting sequence) and 5ng/μl *Pmyo-2::mCherry* into *asah-1(tm495) zdIs5* animals.

#### *Pasah-1::asah-1 cDNA* single copy rescue construct

A 2,044 bp sequence upstream of the *asah-1* start codon was amplified from *C. elegans* genomic DNA library with forward (5′-ACGGCCAGTGCGGCCGCAAAGAGAGAATAATAATCGAGTGAG -3′) and reverse (5′-TCTCGGAGCATATCGATCTTTCTTGACTAGCTCTGAATAGTG -3′) oligonucleotides incorporating *NotI-ClaI* restriction sites. The *Pges-1::asah-1 cDNA* single copy plasmid was digested using *NotI-ClaI* to remove the *ges-*1 promoter and the *asah-1* promoter was inserted using the In-Fusion HD Cloning Kit (Takara Bio). The resultant *Pasah-1::asah-1 cDNA* single copy (SEC) plasmid was injected at 10ng/μl, with 50ng/μl pCFJ2474 (Cas9 expression), 50ng/μl pJW1882 (ttTi4348 targeting sequence) and 5ng/μl *Pmyo-2::mCherry* into *asah-1(tm495) zdIs5* animals.

#### *Pdpy-7::asah-1 cDNA* single copy rescue construct

The 216 bp dpy-7 promoter was amplified from *C. elegans* genomic DNA library with forward (5′- ACGGCCAGTGCGGCCGCCCACGATTTCTCGCAACA -3′) and reverse (5′-TCTCGGAGCATATCGATAAAGAACAGGGTGTGATAAATGA -3′) oligonucleotides incorporating *NotI-ClaI* restriction sites. The *Pges-1::asah-1 cDNA* single copy plasmid was digested using *NotI-ClaI* to remove the *ges-1* promoter and the *dpy-7* promoter was inserted using the In-Fusion HD Cloning Kit (Takara Bio). The resultant *Pdpy-7::asah-1 cDNA* single copy (SEC) plasmid was injected at 10ng/μl, with 50ng/μl pCFJ2474 (Cas9 expression), 50ng/μl pJW1882 (ttTi4348 targeting sequence) and 5ng/μl *Pmyo-2::mCherry* into *asah-1(tm495) zdIs5* animals.

#### *Pmec-4::asah-1 cDNA* single copy rescue construct

The 1,182bp *asah-1* complementary DNA was amplified from a *C. elegans* cDNA library with forward (5′- CAAGTTATAGAATCGATATGCTCCGAGAATTGTCGG -3′) and reverse (5′-GCATTTATCTTAGCCGGCCTACCATGGATAGCATTCTCCCGG -3′) oligonucleotides from Sigma-Aldrich incorporating *ClaI-NaeI* restriction sites. The *Pmec-4::FLP_p2A_H2B_mTurq2* plasmid was digested using *ClaI-NaeI* to remove the *FLP_p2A_H2B_mTurq2* and the *asah-1* cDNA was inserted using the In-Fusion HD Cloning Kit (Takara Bio). The resultant *Pmec-4::asah-1 cDNA* single copy (SEC) plasmid was injected at 10ng/μl, with 50ng/μl pCFJ2474 (Cas9 expression), 50ng/μl pJW1882 (ttTi4348 targeting sequence) and 5ng/μl *Pmyo-2::mCherry* into *asah-1(tm495) zdIs5* animals.

#### *Pges-1::sms-1 gDNA* overexpression construct

sms-1 genomic DNA (4,679 bp) was amplified from C. elegans genomic DNA with forward (5′- AGGACCCTTGGCTAGCATGAAAATGTCTTGGAATCATCAA -3′) and reverse (5′ - GATATCAATACCATGGTCATTCGAAAGCAGGTCGTG -3′ ) oligonucleotides incorporating NheI-NcoI restriction sites. The Pges-*1::asah-1 cDNA* plasmid was digested using NheI-NcoI to remove the *asah-1* cDNA and *sms-1* gDNA was inserted using the In-Fusion HD Cloning Kit (Takara Bio). The resultant *Pges-1::sms-1 gDNA* plasmid was injected at 50ng/μl, with 5ng/ul *Pmyo-2::mCherry* into *zdIs5* animals.

### Microscopy

Worms were anaesthetized using levamisole (0.1 ng/ml) for neuroanatomical scoring. The worms were mounted on 5% agarose pads on glass slides. Images were acquired using a Zeiss Axio Imager M2 and Zen software tools. Figures were prepared using ImageJ and Adobe Illustrator.

### Confocal microscopy

Fluorescence images were taken using an inverted confocal microscope (Leica Stellaris5) with a 63×/1.40 oil immersion lens. Animals were imaged live in levamisole (0.1 ng/ml) on 5% agarose pads on glass sides. MEC-2::mCherry was excited using the 588 nm laser and detected over a 597–673 nm spectral range. The pixel dwell time was 1.41 µs at a scan speed of 400 Hz.

### Phenotypic analysis

#### Animal synchronization

To obtain a synchronised population for neuroanatomical analysis, approximately 20 L4-stage worms of each strain were picked and maintained at 20°C. Upon reaching adulthood, animals were transferred to fresh plates and allowed to lay eggs for 12 h, after which the adults and hatched larvae were removed by washing with M9 buffer. Freshly-hatched larvae (within a 30-min window) were collected and analysed at the indicated time points.

#### Neuroanatomical Analysis

Phenotypic analysis of the PLM neurons was conducted in L1 larvae at the indicated time points. Images of PLM neurites were acquired at 40x magnification using a Zeiss Axio Imager M2 microscope with Zen software. PLM neurite defects were scored based on the presence of a hook at the neurite tip. For analysis of neurite aging, mid-larval stage 4 animals were picked and maintained at 25°C for 2 or 4 days.

#### Neurite length measurement

Wild-type and mutant animals were cultured in parallel. PLM neurons were visualized by fluorescence microscopy in animals carrying the *zdIs5* reporter. Images for PLM neurite length measurements were acquired using the GFP channel under a 40x objective. PLM neurite length was quantified in FIJI by tracing from the center of the PLM cell body to the distal neurite tip. Animal length was measured from the center of the PLM cell body to the tip of the nose.

#### Interpunctum interval analysis

Confocal fluorescence images were analysed using a custom Python-based pipeline. Neurites were traced from the cell body to the anterior tip using GFP fluorescence, and RFP-labelled puncta along the traced neurites were identified. The positions of individual puncta were determined, and the distance between adjacent puncta along the neurite trajectory was calculated to obtain interpunctum intervals. Detection parameters were optimised using representative wild-type and mutant images and applied consistently across samples. Measurements were exported for further statistical analysis.

#### Analysis of Pmec-18::GFP expression

Expression of the *Pmec-18::GFP* transgene in the PLM cell body was imaged using the GFP channel under a 40x objective and quantified quantified in FIJI. mCherry fluorescence in each cell body was used as background.

#### Statistics and reproducibility

Parameters such as the n value, mean ± s.e.m. and significant P values are reported in the figures, figure legends and Source Data. Significance was defined as P < 0.05. Statistical analysis was performed in GraphPad Prism (v9.5) using an ANOVA, followed by Dunnett’s or Tukey’s multiple comparison tests for three or more conditions. An unpaired Student’s t-test was performed if the comparison was for two conditions. All experiments were performed with at least three independent biological replicates (unless specified otherwise in the figure legends) with the investigator blinded to the genotype. No statistical method was used to pre-determine sample size. No data were excluded from analysis. The experiments were not randomized.

## SUPPLEMENTARY FIGURE LEGENDS

**Figure S1. PLM neurite and worm body length measurements a**-**i**, Quantification of PLM neurite length (μm) (**a**, **d**, **g**), worm body length (μm) (**b**, **e**, **h**), and PLM neurite length/worm body length (**c**, **f**, **i**) in wild-type and *asah-1(tm495)* animals. Measurements were taken at 4h PH (**a**-**f**) and 16h PH (**g**-**i)**.

*P* values were determined using an unpaired Student’s t-test. Error bars indicate the s.e.m. Source data are provided.

**Figure S2. Sphingolipid metabolic enzyme epistasis analysis a**, Structure of the *asah-2* locus. *rp182* = 686bp deletion affecting exons 2-4 and causes a frameshift. Black boxes, coding regions; grey boxes, untranslated regions; red line, CRISPR/Cas9-generated deletion allele.

**b**, Quantification of PLM neurite defects at 0, 4 and 16h PH of *asah-1(tm495)*, *asah-2(rp182)*, and *asah-1(tm495)*; *asah-2(rp182)* animals.

**c**, Quantification of PLM neurite defects at 0, 4 and 16h PH of *asah-1(tm495)*, *sphk-1(ok1709)*, and *asah-1(tm495)*; *sphk-1(ok1709)* animals.

**d**, Quantification of PLM neurite defects at 0, 4 and 16h PH of wild-type, *asm-2(tm3746)*, *asm-1(tm5023); asm-2(tm3746)*, *asm-1(tm5023); asm-3(ok1744)*, *asm-2(tm3746); asm-3(ok1744)*, and *asm-3(ok1744); asm-1(tm5023); asm-2(tm3746)* animals.

*P* values were determined using a one-way analysis of variance (ANOVA). Error bars indicate the s.e.m. Source data are provided.

**Figure S3. ASM-2 does not regulate expression of the *mec-18* promoter a**-**b**, Quantification (**a**) and fluorescent images (**b**) of *Pmec-18::GFP* expression in the PLM cell body of wild-type and *asm-2(tm3746)* animals at 4h PH. Scale bar, 10 μm.

*P* values were determined using an unpaired Student’s t-test. Error bars indicate the s.e.m. Source data are provided.

**Figure S4. Loss of neuronal UNC-89 causes transient PLM neurite guidance defects**

Quantification of PLM neurite defects at 4 and 16h PH of *Pmec-18::mCherry* and *Pmec-18::mCherry; unc-89(mir32)* animals.

*P* values were determined using an unpaired Student’s t-test. Error bars indicate the s.e.m. Source data are provided.

**Figure S5. RPM-1/Highwire acts in parallel with ASAH-1 in controlling PLM neurite guidance**

Quantification of PLM neurite defects at 0, 4 and 16h PH of wild-type, *asah-1(tm495)*, *rpm-1(tm495)*, and *asah-1(tm495)*; *rpm-1(tm495)* animals.

*P* values were determined using a one-way analysis of variance (ANOVA). Error bars indicate the s.e.m. Source data are provided.

## SUPPLEMENTARY TABLES

**Table S1. (separate excel file)**

*C. elegans* strains used in this study.

**Table S2. (separate excel file)**

Source data.

