## Supplementary figures and images for "Gut-derived sphingolipids buffer neurodevelopmental wiring errors"

### Supplemental Figure 1

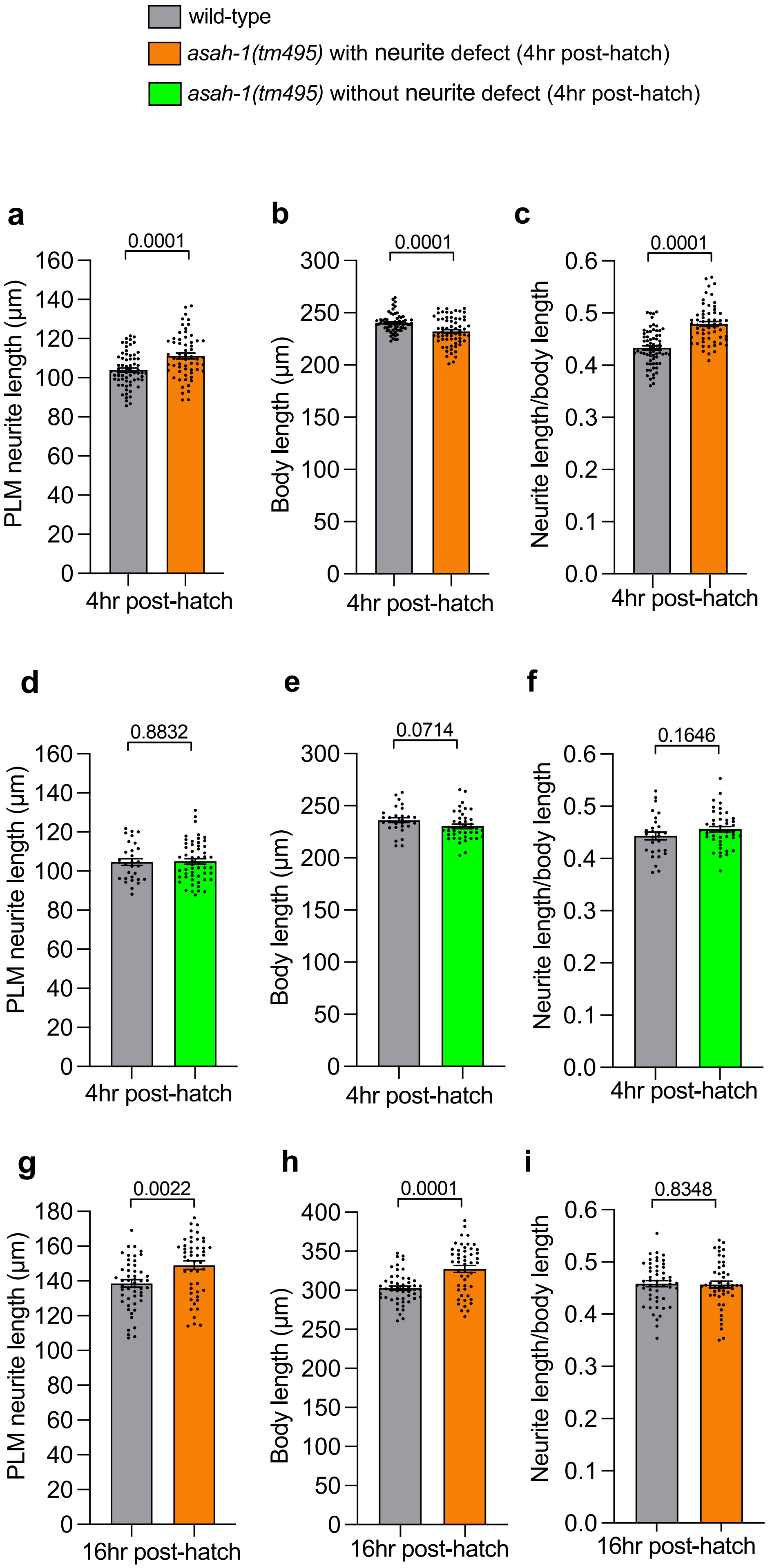

wild-type
asah-1(tm495) with neurite defect (4hr post-hatch)
asah-1(tm495) without neurite defect (4hr post-hatch)
a
0.0001
PLM neurite length (µm)
160
140
120
100
80
60
40
20
0
4hr post-hatch
b
0.0001
Body length (µm)
300
250
200
150
100
50
0
4hr post-hatch
c
0.0001
Neurite length/body length
0.6
0.5
0.4
0.3
0.2
0.1
0.0
4hr post-hatch
d
0.8832
PLM neurite length (µm)
160
140
120
100
80
60
40
20
0
4hr post-hatch
e
0.0714
Body length (µm)
300
250
200
150
100
50
0
4hr post-hatch
f
0.1646
Neurite length/body length
0.6
0.5
0.4
0.3
0.2
0.1
0.0
4hr post-hatch
g
0.0022
PLM neurite length (µm)
180
160
140
120
100
80
60
40
20
0
16hr post-hatch
h
0.0001
Body length (µm)
400
350
300
250
200
150
100
50
0
16hr post-hatch
i
0.8348
Neurite length/body length
0.6
0.5
0.4
0.3
0.2
0.1
0.0
16hr post-hatch

### Supplemental Figure 2

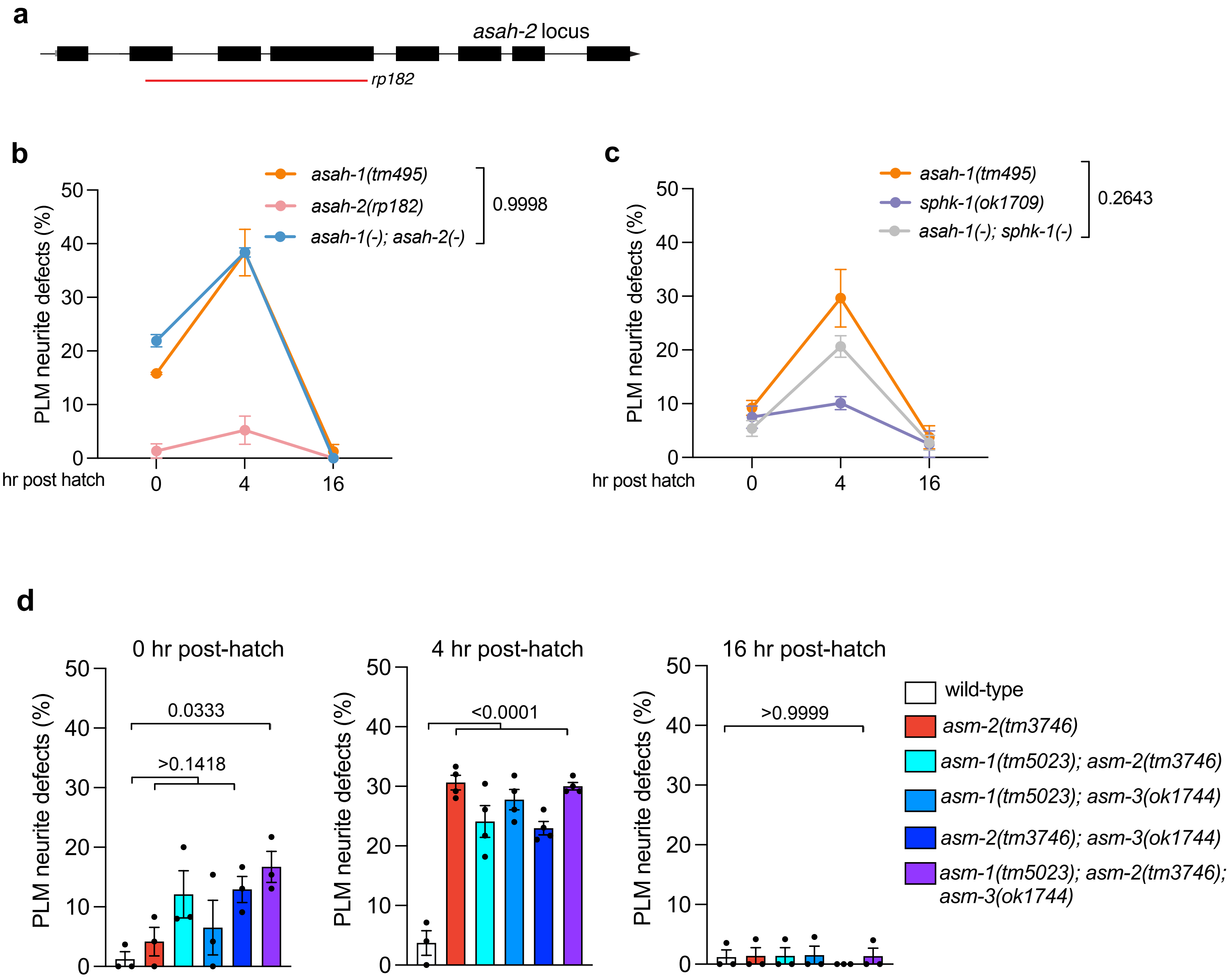

a
asah-2 locus
rp182

b
PLM neurite defects (%)
50
40
30
20
10
0
hr post hatch
0
4
16
asah-1(tm495)
asah-2(rp182)
asah-1(-); asah-2(-)
0.9998

c
PLM neurite defects (%)
50
40
30
20
10
0
hr post hatch
0
4
16
asah-1(tm495)
sphk-1(ok1709)
asah-1(-); sphk-1(-)
0.2643

d
0 hr post-hatch
PLM neurite defects (%)
50
40
30
20
10
0
0.0333
>0.1418

4 hr post-hatch
PLM neurite defects (%)
50
40
30
20
10
0
<0.0001

16 hr post-hatch
PLM neurite defects (%)
50
40
30
20
10
0
>0.9999

wild-type
asm-2(tm3746)
asm-1(tm5023); asm-2(tm3746)
asm-1(tm5023); asm-3(ok1744)
asm-2(tm3746); asm-3(ok1744)
asm-1(tm5023); asm-2(tm3746); asm-3(ok1744)

### Supplemental Figure 3

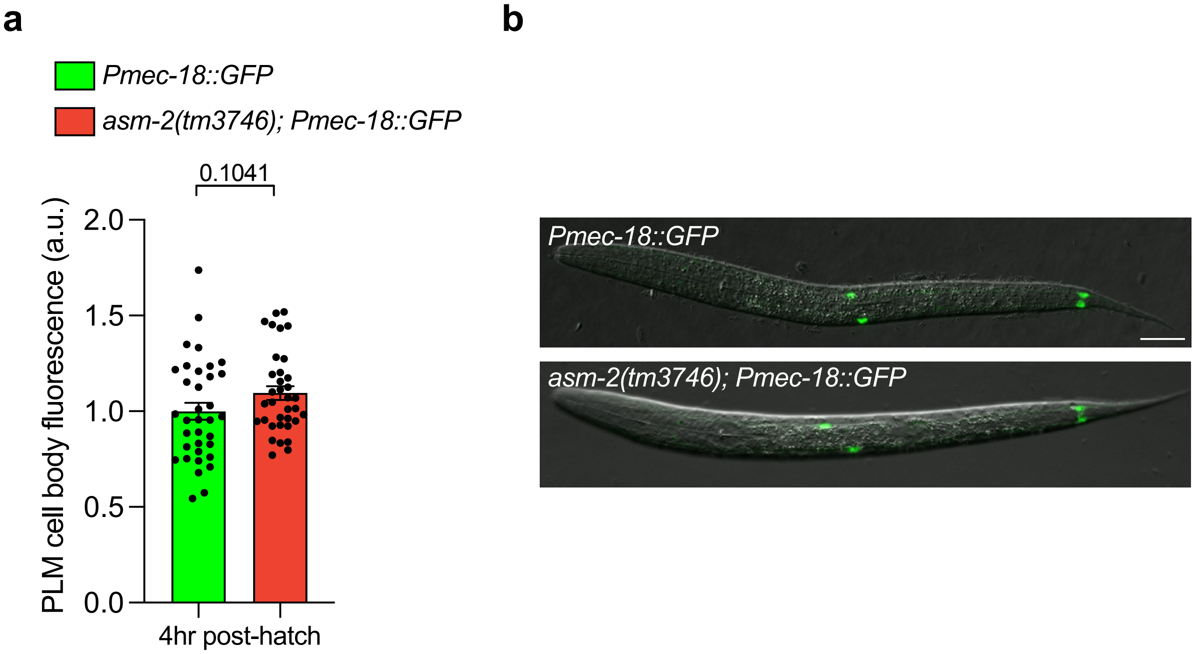

a
Pmec-18::GFP
asm-2(tm3746); Pmec-18::GFP
0.1041
PLM cell body fluorescence (a.u.)
2.0
1.5
1.0
0.5
0.0
4hr post-hatch
b
Pmec-18::GFP
asm-2(tm3746); Pmec-18::GFP

### Supplemental Figure 4

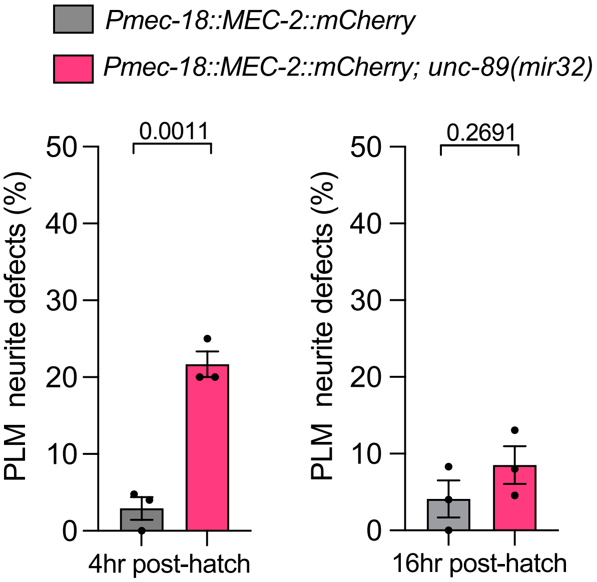

Pmec-18::MEC-2::mCherry
Pmec-18::MEC-2::mCherry; unc-89(mir32)
PLM neurite defects (%)
50
40
30
20
10
0
0.0011
4hr post-hatch
PLM neurite defects (%)
50
40
30
20
10
0
0.2691
16hr post-hatch

### Supplemental Figure 5

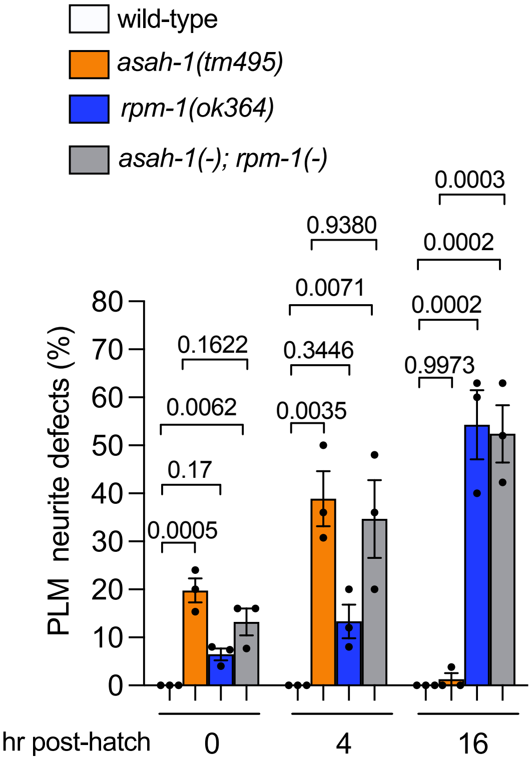

wild-type
asah-1(tm495)
rpm-1(ok364)
asah-1(-); rpm-1(-)
PLM neurite defects (%)
80
70
60
50
40
30
20
10
0
0.1622
0.0062
0.17
0.0005
0.9380
0.0071
0.3446
0.0035
0.0003
0.0002
0.0002
0.9973
hr post-hatch
0
4
16
